# Surprise in the Mind and Brain Tracks Representational Prediction Error in Large Language Models

**DOI:** 10.64898/2026.12.10.772918

**Authors:** Ziwei Zhang, Isabella Summe, Jadyn Park, Kruthi Gollapudi, Yuan Chang Leong, Monica D. Rosenberg

## Abstract

Surprise in language occurs when incoming linguistic information, such as an event in a story, violates expectations. Here we ask what computation drives people’s surprise in narratives. We introduce a measure, representational prediction error, which leverages large language models (LLMs) to quantify similarity between predicted and actual story text. Across two audio stories (one in English, and a second presented in English, Mandarin Chinese, and French), we quantified event-level surprise using human self-reported ratings and a brain-based model of surprise applied to fMRI data. Representational prediction error correlated with self-reported and brain signatures of surprise across events in both stories, suggesting that surprise during narratives is driven by mismatch between representations of expectation and reality in semantic space.

**Significance:** Prediction error, the difference between what we expect and what happens, is a fundamental signal in cognition. Although it is straightforward to compute in situations with a few well-defined outcomes, such as a coin flip, it is difficult in naturalistic settings such as language comprehension, where predictions are more open-ended and high-dimensional. We introduce representational prediction error, which uses large language models to measure the distance between predicted and actual text in a semantic embedding space. Representational prediction error tracked listeners’ self-reported and neural signatures of surprise during stories, while word probability did not. This approach provides a framework for quantifying linguistic surprise in the wild and may extend to other domains where AI models can use internal representations to generate predictions.

## Introduction

Processing unexpected moments like a plot twist in a story poses two fundamental tasks for the mind and brain: to maintain expectations and to compute a surprise signal after observing outcomes. Moments of surprise open the window for us to either maintain or update our existing expectations as they get challenged by what we observe in reality.

One candidate for quantifying surprise is prediction error, formalized as the difference between what we predict and what happens (cf. “prediction surprise”, Modirshanechi et al., 2022). In experimental psychology, prediction error is often studied in tasks where the targets of prediction are clearly defined and constrained, such as reinforcement learning tasks, where participants’ goal is to predict which of a set of choices brings reward (Schultz, 2017). In such tasks, predicted and observed quantities are themselves low-dimensional and explicitly defined (for example, a predicted and observed reward value or a spatial location). Thus, prediction error is tied to a specific hypothesis about reward contingencies, environmental structures, or the physical and social properties of a set of stimuli.

However, these existing measures of prediction error do not transfer to naturalistic situations such as narrative comprehension. Unlike the constrained prediction spaces in learning tasks, predictions about upcoming words and events in a story are open-ended: the space of plausible continuations is large and ill-defined. Consider an example: “The athlete stood at the starting line and felt __.” One might anticipate “nervous” considering a set of constraints: it is an adjective, describes a kind of emotion, and fits the narrative context of an athletic competition. Yet these constraints narrow the pool of plausible words, they do not fix the meaning. “Nervous” and “confident” both meet the constraints, but they carry the opposite meanings for the unfolding narrative. A theory of surprise in naturalistic language comprehension therefore requires representational similarity in the semantic space of expected and outcome text.

To formalize linguistic surprise in the semantic space, we introduce a novel metric—representational prediction error—that leverages Large Language Models’ (LLMs) contextual embeddings to quantify surprise as the mismatch between representations of the predicted and observed texts. Representational prediction error directly operates in the internal embedding space in LLMs where a word’s meaning in context is encoded, capturing how far the observed outcome sits from what was predicted across the many dimensions that jointly constitute meaning.

To examine whether representational prediction error reflects human surprise during naturalistic story listening, we relate it to two complementary measures: continuous self-reports of surprise collected while participants listened to narratives, and the dynamics of a brain network previously shown to track belief-inconsistent surprise—surprise that violates one’s belief about the current situation—across different cognitive tasks (Zhang & Rosenberg, 2024). Together, these behavioral and neural measures allowed us to ask whether representational prediction error serves as a computation theory behind subjective experience of surprise during naturalistic narrative comprehension.

In addition, we compared representational prediction error with negative log-probability, an established measure for linguistic surprise that quantifies negative logarithm value of how likely an observed word is given its context (Hale, 2001; Levy, 2008a). Negative log-probability has been validated across decades of psycholinguistic research, predicting reading times (Demberg & Keller, 2008; Wilcox et al., 2023), fixation durations (Ehrlich & Rayner, 1981), intracranial electroencephalogram (iEEG) activity during natural speech perception (Goldstein et al., 2022a), and the N400, an event-related potential (ERP) from electroencephalogram (EEG) (Frank et al., 2015; Kutas & Hillyard, 1980, 1983, 1984). A probability lacks the strength to distinguish two equally possible word continuations with different meanings. We therefore asked whether representational prediction error captures subjective experience of surprise during narratives that negative log-probability does not by relating both with continuous self-reports and brain network model of surprise.

In two distinct multi-lingual narrative stories and four independent groups of participants (one presented in English and another one presented in English, Mandarin Chinese, and French), we found that representational prediction error aligned with participants’ self-reported surprise and dynamics in belief-inconsistent surprise brain network, while negative log-probability did not. These results suggest that experienced linguistic surprise is the mismatch between the mind and brain’s representations of predicted and actual information.

## Results

### Self-reported narrative surprise is consistent within and across languages

To measure subjective experiences of surprise, we asked participants to listen to a naturalistic audio narrative, *Paranoia* (Finn et al., 2018) (*n* = 29), while providing continuous, moment-to-moment ratings of surprise using a slider scale ranging from “not surprised” to “completely surprised”. They were instructed to adjust the slider whenever their level of surprise changed, with surprise defined in terms of violations of expectations about events or words in the unfolding story (see *Methods*). Instructions included “I feel surprised when I feel that I did not expect the events in the clip” or that “I did not anticipate the word or words I heard in the clip”. Continuous ratings were chosen because they provide a way to capture subjective surprise dynamics and have been used to probe other subjective states (Song et al., 2021).

To assess consistency in participants’ self-reported surprise, we calculated the inter-subject correlation (ISC) in subjective ratings. We first interpolated word-level surprise ratings by assigning the surprise values of words in between two ratings with forward filling (e.g., rating at time *t* is 10 and time *t+1* is 15, the words spoken between *t* and *t+1* are assigned a rating of 10). We then manually segmented the stories into events, which provide natural units of experience over which predictions are generated and updated (Zacks et al., 2011; Zwaan & Radvansky, 1998). Events were defined as segments marked by substantial shifts in narrative direction (e.g., changes in topic, setting, time, or character focus). Experimenters manually segmented the story based on this criteria, yielding 61 events (average length=56.55 words) in *Paranoia*. Calculating the Pearson correlation between each participant’s event-level surprise rating and the mean ratings from all other participants revealed significant consistency in participants’ self-reported surprise (*r_Paranoia_*=0.335, *p*=0.001; **Fig. 1**).

**Figure 1.**
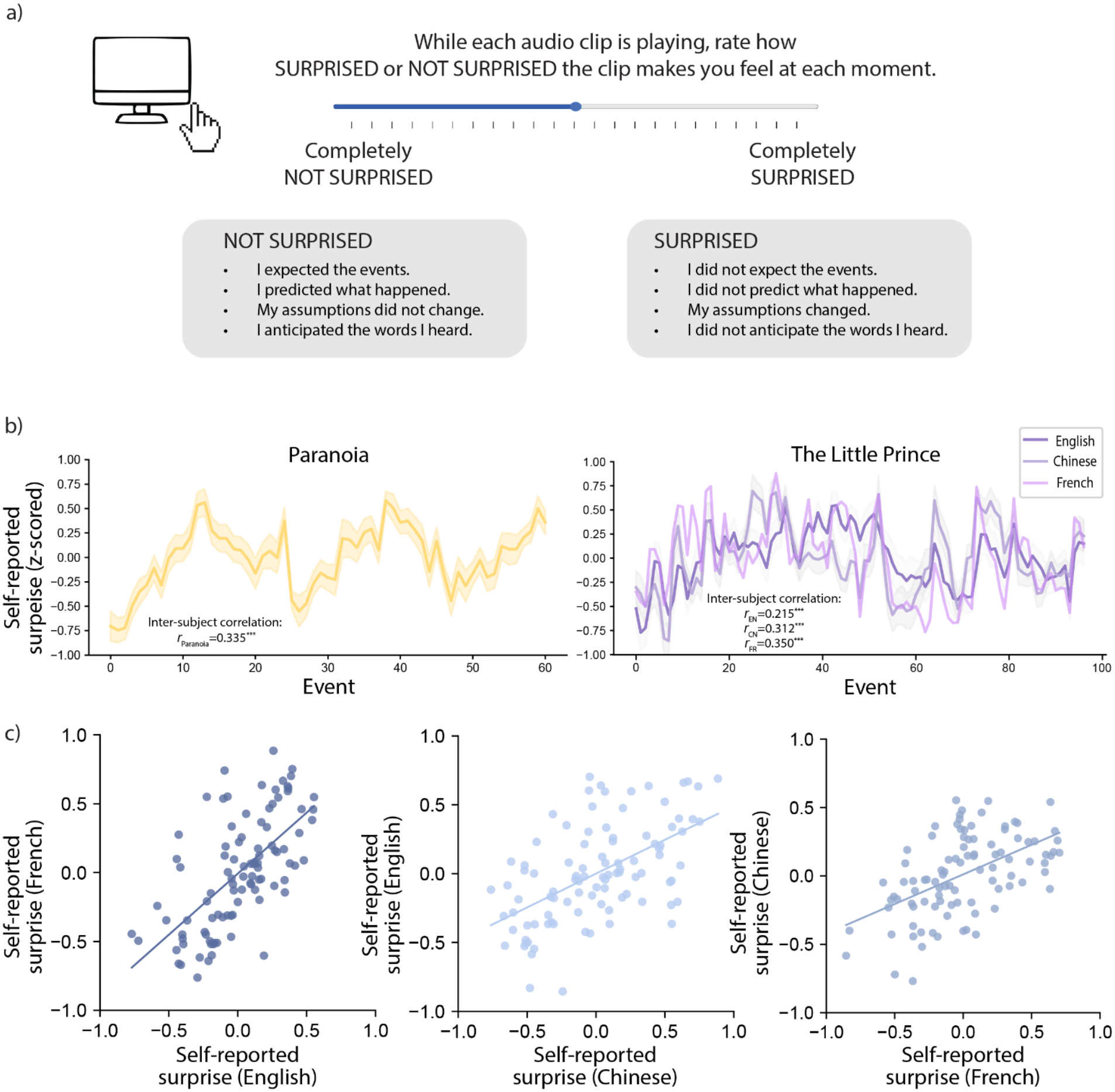
Self-reported surprise task and consistency of ratings within and across stories. a) In a behavioral rating task, participants were instructed to provide continuous ratings of how surprised or not surprised they felt while listening to the audio story. Simplified instructions are shown. b) Self-reported surprise ratings for story *Paranoia* and *The Little Prince.* Inter-subject Pearson correlation for each story or language is reported. c) Relationships between self-reported surprise between pairs of languages in *The Little Prince*. All statistical significance was determined based on non-parametric testing at threshold *p* < .05.

To validate that this consensus is about shared understanding of the semantic content of the story rather than low-level acoustic features that are specific to a given language, we ran Study 2, where three separate groups of participants listened to another story told in one of three languages. Participants listened to the first two chapters of *The Little Prince* in English (n=30), Mandarin Chinese (n=30), or French (n=17, for analysis of rating consistency, see **SI Fig. 1**) while performing the same continuous subjective rating task as Study 1. All participants self-identified as fluent speakers of the language in their condition. We performed the same interpolation steps on the surprise ratings before segmenting them into events. Event boundaries for *The Little Prince* were determined by the first author (Z.Z.) in the English version and then aligned with the Mandarin Chinese and French translations to ensure semantic correspondence for events across languages, which resulted in 97 events (average length=31.98 English words).

We assessed consensus across people within each story and across the three stories told in different languages. We found consistent surprise ratings both within-language (ISC: *r_EN_*=0.215, *r_CN_*=0.312, *r_FR_*=0.350; all *p*=0.001; **Fig. 1, SI Fig. 2**) and across languages (*r_EN-CN_*=0.167, *r_EN-FR_*=0.177, *r_CN-EN_*=0.205, *r_CN-FR_*=0.202, *r_FR-EN_*=0.284, *r_FR-CN_*=0.269; all *p*=0.001; **Fig. 1, SI Fig. 2).** This suggests that self-reported surprise ratings are driven by shared narrative semantics.

### LLM representational prediction error predicts self-reported surprise

When stories take an unexpected turn we feel surprised. Such moments reflect violations of expectations about how events will unfold. We propose that a computation that underlies our subjective experience of surprise needs to take into account the semantic dissimilarity between predicted and actual texts. To this end, we introduce representational prediction error, which quantifies surprise as the dissimilarity between large language model (LLM) embeddings of predicted and actual narrative text. To do so, we used LLaMA-3.1-8B (Touvron et al., 2023) to generate predictions of upcoming text for the English and French stories, and a model primarily trained on texts in Chinese, Qwen-2.5-7B-Instruct (Yang et al., 2024) for the story in Mandarin Chinese (for a comparison between models that are and are not trained primarily on Chinese, see **SI Table 1.**). We then calculated representational prediction error in three steps: 1) using LLMs to generate predictions about the next token given preceding context, 2) extracting the semantic embedding of the predicted texts in LLMs and that of the actual texts, and 3) calculating the cosine dissimilarity between the embedding of the predicted continuations and that of the actual texts (**Fig. 2a**). After calculating representational prediction error, values were averaged within events, consistent with the subjective ratings.

**Figure 2.**
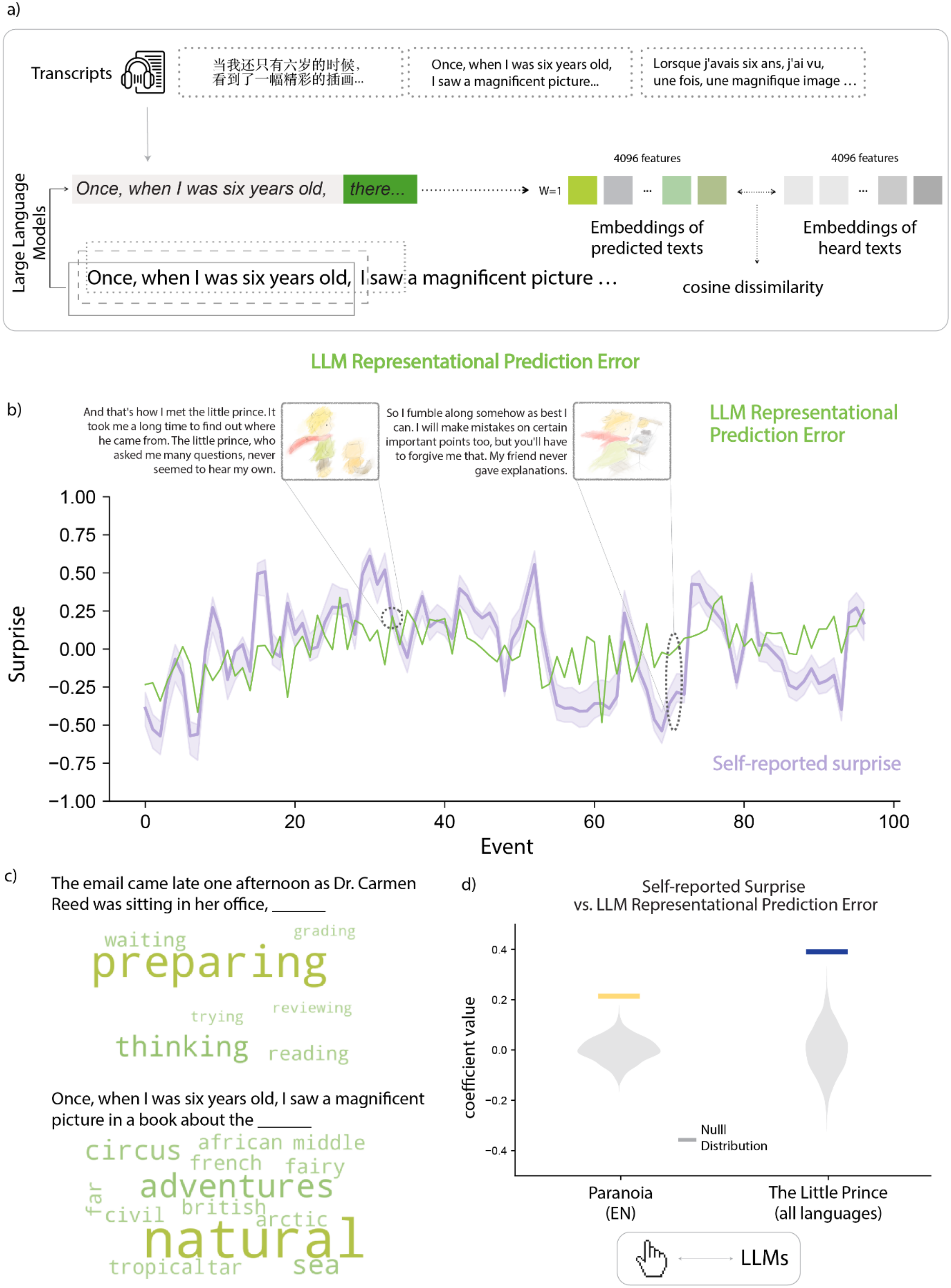
Representational prediction error calculation from Large Language Models (LLMs). a) Four naturalistic spoken narratives were used as stimuli for human participants and as input to LLMs, including one story called *Paranoia* in English and *The Little Prince* in English, Mandarin Chinese, and French (example excerpts shown). To approximate linguistic expectations, LLMs were given all preceding words as context to generate predicted continuations of the upcoming W=1 token (green). To operationalize representational prediction error, we computed the cosine dissimilarity between embeddings of LLM-generated predictions and the embeddings of the observed narrative continuations. b) LLM-representational prediction error (green) and self-reported surprise (purple) across events in *The Little Prince*. c) Example continuations generated by LLMs for the story *Paranoia* (top) and *The Little Prince* (bottom). d) Results of regression model predicting self-reported surprise from representational prediction error. Values of the model coefficient for representational prediction error are shown. Statistically significance was determined based on non-parametric testing at threshold *p* < .05.

We ran statistical models predicting human ratings of surprise at the event level from LLM-derived representational prediction error, event order in the story (i.e., 1–number of events), and auditory nuisance regressors (e.g., prosody, fundamental frequency, loudness, etc., see *Methods*). The model for *The Little Prince* included a random effect of language. Representational prediction error predicted human’s self-reported surprise in all stories (*Paranoia*: *β_W=1_*=0.204, *p*=0.001; *The Little Prince*: *t_W=1_*=0.380, *p*=0.001; **Fig. 2**). When analyzed separately by language for *The Little Prince*, representational prediction error aligned with human ratings in stories presented in English and Mandarin Chinese (EN: *β_W=1_*=0.488, *p*=0.001; CN: *β_W=1_*=0.445, *p*=0.012) and a non-significant relationship in the predicted direction in the story presented in French (FR: *β_W=1_*=0.207, *p*=0.327). These results suggest that representational prediction error captures subjective surprise in linguistic contexts and across languages.

### Brain model of surprise predicts self-reported surprise and LLM-representational prediction error

We demonstrated that LLM-based representational prediction error predicts subjective surprise. Next we tested whether a brain signature of surprise derived from an independent psychological paradigm shows converging evidence.

Previously, we developed the surprise edge-fluctuation-based predictive model (EFPM), a brain network model whose interactions, measured via fMRI, predicted surprise dynamics in both active learning and passive viewing tasks (Zhang et al., 2024). This brain network model was built based on co-fluctuations between every region pair in the brain (a total of 268 nodes and 35778 edges), resulting in 1115 edges in the high-surprise network and 1216 edges in the low-surprise network. Here, we test whether LLM-derived measures of representational prediction error also covary with the dynamics of this brain network during story comprehension. Because narrative listening involves different sensory experience from the tasks the model was trained on, we specified in advance that network strength would be computed over a computationally lesioned model excluding visual and motor edges, recomputing strength over the remaining edges (see **SI Table 2** for the anatomy of this brain network).

We ran a regression model predicting human ratings of surprise from brain EFPM strength (averaged per story event), event order, and nuisance regressors. The model for *The Little Prince* included a random effect of language. This model revealed that the lesioned surprise EFPM predicted human-rated surprise in both stories (*Paranoia*: *β*=0.815, *p*=0.048; *The Little Prince*: *β*=0.419, *p*=0.009; **Fig. 3b**). When examined separately for each of the three languages, this relationship held in the story told in Mandarin Chinese and French but showed the opposite relationship in English (EN: *β*=-1.118, *p*=0.003; CN: *β*=0.960, *p*=0.001; FR: *β*=0.665, *p*=0.006).

**Figure 3.**
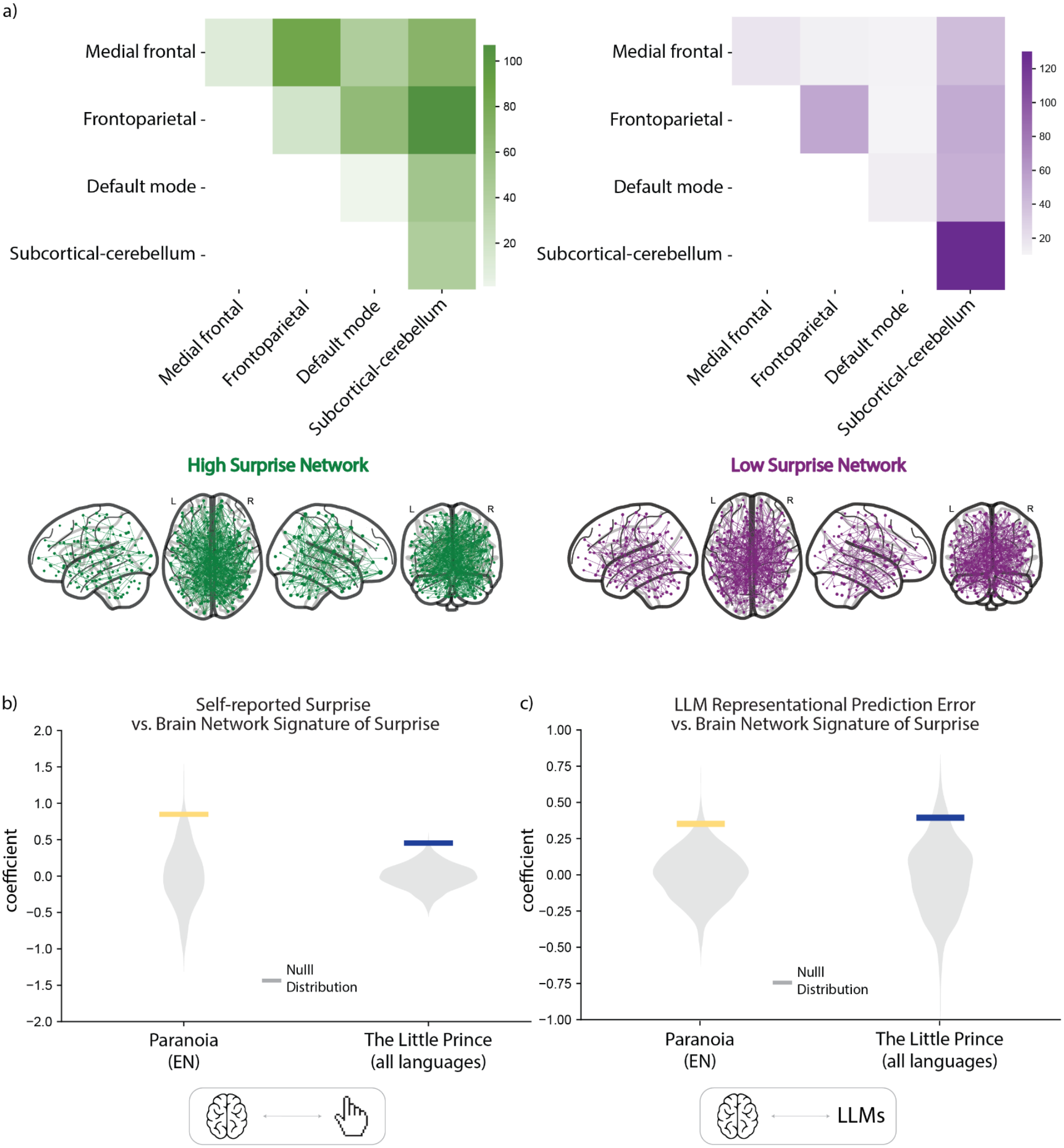
Brain network model of surprise. a) Regional interactions in the brain (edges). Color represents the number of edges distributed in each of the four networks for the high (green) and low (purple) surprise networks. b) Results of regression model predicting self-reported surprise from brain network model of surprise. c) Results of regression model predicting brain network model of surprise from representational prediction error. T values for the predictors of interest are shown. Statistically significance was determined based on non-parametric testing at threshold *p* < .05.

To test whether the surprise EFPM was sensitive to LLM-representational dissimilarity, we predicted event-level surprise EFPM strength from LLM-representational prediction error, event order, and auditory nuisance regressors. The model for *The Little Prince* again included a random effect of language. The surprise EFPM predicted LLM-representational prediction error in *Paranoia* (*Paranoia*: *β_W=1_*=0.331, *p*=0.042; **Fig. 3c**) but not *The Little Prince* (*β_W=1_*=0.373, *p*=0.129; **Fig. 3c**). Separate regression models for each language revealed that the surprise EFPM predicted greater LLM-representational prediction error in *The Little Prince* told in Mandarin Chinese and French but showed the opposite relationship in English (CN: *β_W=1_*=1.083, *p*=0.009; FR: *β_W=1_*=1.007, *p*=0.018; EN: *β_W=1_*=-1.036, *p*=0.014).

These results suggest that a brain network defined to predict surprise in an independent group of participants performing a learning task generalized to track the surprise level of story events rated by humans and LLMs. These findings provide converging evidence that surprise as measured with both neural dynamics and subjective experience reflects representational prediction error.

### Negative log-probability does not predict self-reported and brain-based surprise

Negative log-probability, the log-probability of an observed word given its preceding context, has been the main operationalization of linguistic surprise (Barto et al., 2013; Tribus, 1961). We derived it directly from the same LLMs used to calculate representational prediction error, allowing a comparison between the two. Although negative log-probability and representational prediction error share the same underlying LLM representations, they diverge in an important way: because probability distribution is spread across many equally valid candidates. A semantically expected word like “anxious” carries high negative log-probability because “nervous,” “uneasy,” and many synonyms are equally plausible. Representational prediction error, by contrast, is computed over similarities in meanings, where “nervous,” “anxious,” and “uneasy” are close together in embedding space. This dissociation suggests the two measures capture distinct aspects of expectation violation, motivating us to separately evaluate them against behavioral and neural signatures of surprise.

For each word in each story’s transcript, we extracted the conditional probability assigned by the model to the tokens corresponding to that word computed as −log *p*(word | context) (**Fig. 1**). We first asked whether LLM-based negative log-probability and representational prediction error capture distinct aspects of linguistic prediction. The two were significantly correlated (*Paranoia*: *Rho_W=1_*=0.256, *p*=0.045; *The Little Prince*: *Rho_W=1_*=0.334, *p*=0.002; see **SI Table 3, 4** for correlation results and **SI Fig. 5** for time courses by story). This relationship suggests that negative log-probability and representational prediction error captured overlapping but distinct aspects of linguistic expectation violation (**Fig. 2**).

To investigate whether this probability-based measure captures subjective and neural measures of surprise, we ran the same regression models predicting self-reports or surprise EFPM time courses from negative log-probability and nuisance regressors. LLM-negative log-probability did not predict self-reported surprise in either *Paranoia* (*β_W=1_*=-0.428, *p*=0.091) nor any of the languages in *The Little Prince* separately (EN: *β_W=1_*=0.027, *p*=0.804; CN: *β_W=1_*=-0.387, *p*=0.186; FR: *β_W=1_*=0.057, *p*=0.749; **SI Fig. 4, SI Table 5**) or when combined (*β_W=1_*=0.003, *p*=0.965; **SI Fig. 3, SI Table 6**). Similarly, LLM-negative log-probability was not associated with the neural surprise signal in either dataset (*Paranoia*: *β_W=1_*=-0.288, *p*=0.717; *The Little Prince*: EN: *β_W=1_*=0.088, *p*=0.818; CN: *β_W=1_*=0.309, *p*=0.661; FR: *β_W=1_*=0.654, *p*=0.147; combined: *β_W=1_*=0.167, *p*=0.542; **SI Fig. 3, 4 and SI Table 7, 8.**).

To test whether representational prediction error tracked human surprise more closely than negative log-probability, we ran the similar mixed effects models as before with the exception that both measures were included as regressors. After controlling for negative log-probability, representational prediction error was a significant predictor of subjective ratings (*Paranoia: β_W=1_*=4.662, *p*=0.001; *The Little Prince*: *β_W=1_*=4.531, *p*=0.001) and brain signature of surprise in one of the two stories (*Paranoia: β_W=1_*=2.017, *p*=0.042; *The Little Prince*: *β_W=1_*=1.312, *p*=0.197). On the other hand, after controlling for representational prediction error, negative log-probability was a negative predictor of self-reported surprise (*Paranoia: β_W=1_*=-2.198, *p*=0.034; *The Little Prince*: *β_W=1_*=-1.358, *p*=0.163) and non-significant predictor of brain signature of surprise (*Paranoia: β_W=1_*=-0.428, *p*=0.647; *The Little Prince*: *β_W=1_*=0.213, *p*=0.854).

Thus, despite shared information between negative log-probability and representational prediction error, representational prediction error tracked human self-reported and brain-based surprise more closely. This suggests that integrating expectation violations across the full structure of an event’s representational space captures aspects of how we experience linguistic surprise that semantic-agnostic likelihood estimate does not.

**Figure 4.**
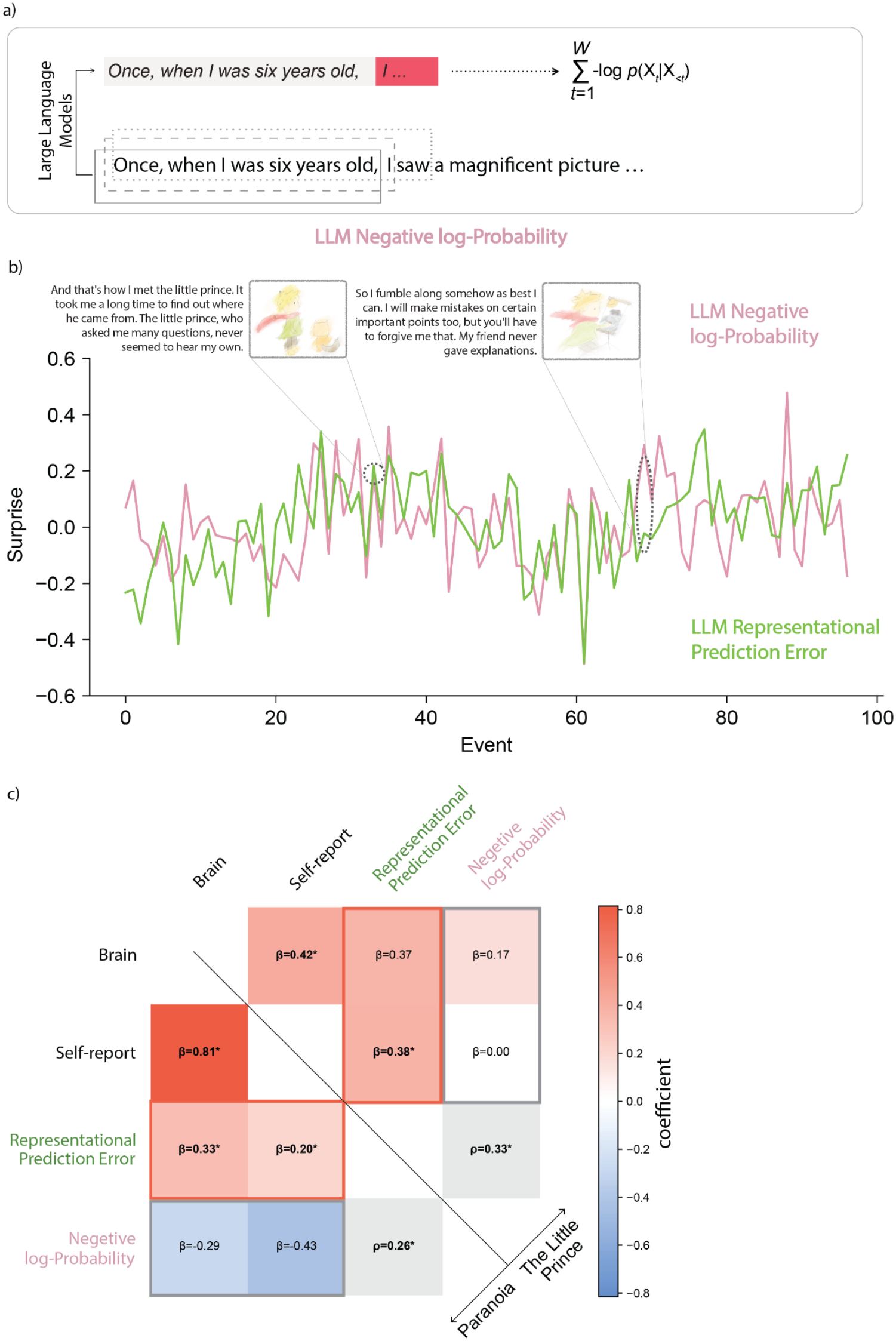
Negative log-probability calculation from Large Language Models. a) To calculate negative log-probability, we took the negative log probability given preceding context for upcoming *W* words (pink). b) LLM-representational prediction error (green) and negative log-probability (pink) across narrative events in *The Little Prince*. c) Cells in the matrix show coefficient values from regression models relating LLM representational prediction error or negative log-probability to self-reported surprise, to brain-network-based estimates of surprise, and relating brain-network-based estimates to human self-reports. The gray cell shows the Spearman *ρ* between representational prediction error and negative log-probability. The lower triangular matrix notes results for *Paranoia* and upper triangular matrix notes *The Little Prince*. The highlighted blocks mark the relationships between human measures and representational prediction error (red) and negative log-probability’s (gray), respectively. For *The Little Prince*, language was a random effect in the mixed effects model. Asterisks denote statistically significant effects based on non-parametric testing (*p* < .05).

## Discussion

We introduced representational prediction error, computed as the dissimilarity between large language model embeddings of its predicted and the observed text. This measure predicted both event-level self-reported surprise and dynamics in a brain network signature of surprise. These findings suggest that surprise during naturalistic narrative comprehension reflects a mismatch in semantic representational space and position representational prediction error as a computational framework for studying how listeners construct and update beliefs about an unfolding narrative.

Computational accounts of linguistic surprise have largely converged on the negative log-probability of an observed word given its preceding context (Hale, 2001; Levy, 2008b), linking lexical predictability to processing difficulty reflected by reading times, eye fixation durations, and neural markers including N400 ERP amplitude (Frank et al., 2015; Kutas & Hillyard, 1980, 1983, 1984) and intracranial EEG signals in the temporal lobe (Goldstein et al., 2022b). Yet negative log-probability has two limitations when it comes to measuring subjective surprise: semantic insensitivity and lexical competition. First, two candidate words can have the same probability of occurring but mean different things: both “confident” and “nervous” might be equally plausible continuations of the same sentence but lead to diverging narrative interpretations. Negative log-probability might not be sensitive enough to this semantic difference. Second, negative log-probability scales with the size of the candidate words, such that a single word carries high surprisal when many equally valid alternatives exist. A listener who expected “nervous” and heard “anxious” should not necessarily feel a higher level of surprise than if they heard “confident” simply because of many synonyms.

Surprisal, or negative log-probability, is a representation-agnostic measure: it compresses factors that contribute to a word’s probability, what Levy (2008b) called a “bottleneck”, and obscures which dimensions of expectation were actually violated (Slaats & Martin., 2025).

Probability measures of surprise cannot fully capture the cognitive mechanisms of language comprehension because meaning is constructed from rich representations. Converging evidence supports this dissociation: using MEG and pupillometry during naturalistic speech listening, Gehmacher et al. (2026) found that lexical surprise was tracked mainly in the auditory cortex, while, semantic prediction error—measured as the cosine distance between the embedding of the actual word and a probability-weighted average of the top-K candidate of the next word—was tracked in a broader cortical network and was specifically related to a brainstem-pupil signal that is gated by an error threshold. Additionally, when reading requires reconstructing meanings over time, surprisal was not related to rereading patterns (Timkey et al., 2025). Similarly, surprisal did not align with participants’ event segmentation, while a measure derived from semantic representation did (Kumar et al., 2023). Together, these findings clarify the domain each theory is suited for: surprisal captures lexical processing cost, while representational prediction error captures semantic expectation violation.

Predictive coding frameworks propose that predictions are maintained and violated at multiple levels of the cortical hierarchy (Friston & Kiebel, 2009; Rao & Ballard, 1999; Gabhart et al., 2025). At the lower linguistic feature level, there are lexical and syntactic rules that constrain the prediction about what word might appear and a violation of these rules induce behavioral and neural responses—including pupil dilation and N400 ERP—and is well-quantified by negative log-probability (Levy, 2008b). At a higher semantic level, linguistic inputs are used to construct meaning and maintain prediction about what linguistic inputs are about (e.g., what topic is being discussed and why). Event cognition suggests that we segment continuous experience into discrete events at boundaries where situations shift (Zacks et al., 2007; Zwaan & Radvansky, 1998). Importantly, we also generate predictions about upcoming events, making events a unit at which these predictions can be confirmed or violated (Kurby & Zacks, 2008; Zacks et al., 2011).

A computational theory of linguistic surprise, therefore, should be able to capture the full structure of a listener’s expectations including lower level predictions that hinge on syntactic and lexical constraints and higher level predictions about unfolding events and meanings (Kuperberg & Jaeger, 2016). LLMs meet this goal because they track multiple levels of linguistic processing. Wilcox et al. (2024) showed that LLMs (GPT2 and GPT3) are sensitive to syntactic island effects. LLMs can also encode hierarchical semantic information reflected in the human brain during naturalistic narrative listening (Caucheteux et al., 2023; Heilbron et al., 2022). Here, our findings that LLM representational prediction error—but not negative log probability—aligns with human self-reported surprise across languages supports that linguistic surprise relies on semantic deviation from prediction.

We asked whether the neural signature of surprise during narrative listening reflects the same level of expectation about narrative events. We showed that neural signatures of belief-inconsistent surprise (Zhang & Rosenberg, 2024) tracked human subjective reports of surprise and LLMs-derived representational prediction errors. This network was originally defined in an independent group of participants performing a learning task with occasional belief-violating outcomes (McGuire et al., 2014) and spanned connections within and between the frontoparietal, default-mode, and subcortical-cerebellum regions. This suggests that representational prediction error captures the violation of an internally maintained belief of what is happening in the story. The involvement of default mode and frontoparietal regions is consistent with this interpretation, as these systems are consistently found to implicate narrative comprehension (Hasson et al., 2008; Simony et al., 2016; Yeshurun et al., 2021), mental simulation (Buckner & Carroll, 2007) and the maintenance and updating of situation models (Zacks et al., 2007).

Our neural results converge with existing findings on cortical correlates of lexical surprise to reveal a hierarchical account: representational prediction error and negative log-probability index prediction error at different levels of the prediction hierarchy. Cortical regions differ systematically in the timescale over which they integrate incoming information: early auditory and temporal regions respond to short windows spanning individual words and phrases, while higher-order regions including DMN and frontoparietal cortex integrate information over longer windows spanning sentences, paragraphs, and narrative arcs (Chang et al., 2022; Hasson et al., 2008; Lerner et al., 2011). The N400, localized primarily to superior and middle temporal gyrus with contributions from inferior frontal gyrus (Lau et al., 2008), falls within this short-window regime, consistent with its sensitivity to lexical information. Our belief-inconsistent surprise network, by contrast, reflects prediction processes that rely on longer timescales. Together, this converging evidence supports a hierarchical account in which negative log-probability and representational prediction error index prediction error at different levels of the cortical processing hierarchy.

The functional importance of belief-inconsistent surprise is not unique to language. Our results speak to a broader theoretical point about how prediction error can be formalized in naturalistic settings. Across perception, learning, and social cognition, surprise signals a meaningful deviation from expectation, often demanding updates to internal models and shaping what is encoded, attended to, and remembered. Yet treating prediction error as the difference between prediction and outcome—the standardized approach in laboratory paradigms—poses a fundamental challenge for generalization to tasks that we perform in a naturalistic environment. Cognition in the wild is high-dimensional and contextual and the space of possible predictions is often difficult to enumerate. We need a measure of dissimilarity between predicted and observed states in a shared representational space.

Converging evidence across sensory domains suggests that the brain computes prediction error based on representation. In olfaction, representational drift in the brain alters how stimuli are encoded without changing their identity (Natrajan & Fitzgerald, 2025), suggesting that the brain distinguishes odor information using the geometry of representational space, not just categorical outcomes. In fact, Becker et al. (2026) showed that “similarity-based” novelty (how different a stimulus looks from what came before) better accounted for novelty responses in mouse primary visual cortex in passive viewing tasks and exploration behaviors in an unfamiliar maze, compared to “count-based” novelty (defined simply as how rarely a stimulus has been encountered). Together, these works suggest that the dissimilarity in representational space is not specific to language and it reflects a general computation principle that the biological system uses to track expectation violation.

This principle may generalize to artificial systems that use internal representation to encode prediction. Large-scale models fine-tunned on human behavioral data have been shown to capture human performance across a range of cognitive tasks where prediction error is relevant, including learning and decision making tasks (Centaur model in Binz et al., 2024), and vision-language models like CLIP have been used to represent states in reinforcement learning paradigms (Radulescu et al., 2022). There has been a growing call to study learning and cognition in the wild (Wise et al., 2023): learning about the environment through real-world navigation, playing games (Allen et al., 2023), and making social inferences about others (Wu et al., 2025). Representational prediction error offers a potential solution: given a generative model—an AI model that is capable of making predictions based on its internal representation—expectation violation can be directly calculated in the embedding space.

We note that several open questions remain unexplored in the current work. First, we observed an unexpected negative relationship between representational prediction error and brain network signature of surprise in the English version of *The Little Prince*. The relationship was positive as expected in the Mandarin and French versions and when all three languages were considered together. One possible explanation is that *The Little Prince* is widely translated and quoted, and English text is typically far more heavily represented in LLM training corpora of the model we used for the English story, so it may have predicted word continuations in English from memory rather than from context. This process would reduce prediction error most at moments that are least predictable from context alone, which are the moments listeners find most surprising, and could weaken or invert the expected relationship. Consistent with this speculation, *Paranoia*, a story written by the research team, showed the expected positive relationship. One caveat is that we cannot test this account directly. Training corpora are not fully disclosed, and we did not ask participants about prior familiarity with the story, which may also have shaped human surprise. Future work should consider newly written narratives or measuring participants’ prior exposure and memory about an existing, relatively known narrative.

Second, the naturalistic narratives used here were optimized for ecological validity rather than experimental control. Future work using constructed stimuli that independently vary lexical and semantic uncertainty would provide a more targeted test of the dissociation between representational prediction error and negative log-probability (Block & Baldwin, 2010; Friederici, 2002; Levy, 2008b). Last, model properties, including training corpora, tokenization schemes, architectural design, and generation parameters, may affect the predictions they generate. Consistent with this, we found better alignment with human and brain signatures of surprise with a model trained on corpora in the same language as one of our stories (The Little Prince in Mandarin Chinese), suggesting that training language plays a role in predicting surprise. Future work could systematically examine how these factors influence alignment between LLMs’ representational prediction errors and human surprise.

When we listen to a story, our mind and brain constructs meaning, expectation, and belief. Representational prediction error states that we feel surprised when we register a mismatch between what we predicted and what arrived and aligned with both subjective reports and brain network dynamics. This suggests that distance between predicted and observed meaning is a fundamental computation when our minds register surprise in the uncertain world.

## Materials and Methods

### Story Listening Task

#### Study 1

##### Participants

30 participants were recruited for the story listening task in-person experiment for the story *Paranoia* (Finn et al., 2018) using SONA system (mean age = 22 years, SD = 3.80, range = 18–34; 21 female, 7 male, 1 gender non-conforming, 1 “other”). Participants self-identified their race and ethnicity: 33.3.% White (n = 10), 40.0% Asian (n = 12), 6.70% Black or African American (n = 2), 10.0% chose “more than one race” (n = 3), 6.70% chose “other” (n = 2), and 3.30% did not report (n = 1). In terms of ethnicity, 23.3% identified as Hispanic/Latino (n = 7).

We decided a-priori to exclude participants if they made fewer ratings than the number of minutes in the story. One participant was excluded in the *Paranoia* story (number of ratings < 20). Final analyses were performed on the remaining 29 participants for *Paranoia*. This study was approved by the relevant University of Chicago Institutional Review Board, and participants gave informed consent and were compensated for their participation.

##### Task

Participants were instructed to provide real-time surprise ratings via a slider (ranging from “completely not surprised” on the left end to “completely surprised” on the right end). They were told to adjust the slider whenever their level of surprise changed. Participants saw the following instructions before starting each run: While each audio clip is playing, you will rate how “surprised” or “not surprised” the audio clips make you feel at each moment. I feel “surprised” when I feel that 1) I did not expect the events in the clip. 2) I did not predict what happened in the clip. 3) My assumptions about what would happen in the clip changed. 4) I did not anticipate the word or words I heard in the clip. I feel “not surprised” refers to when I feel that 1) I expected the events in the clip. 2) I predicted what happened in the clip. 3) My assumptions about what would happen in the clip did not change. 4) I anticipated the word or words I heard in the clip. Please note that the middle of “surprised” and “not surprised” indicates some surprise. After each story, participants answered questionnaires about the content of the story. The story *Paranoia* is written by author E.S.F. and is available in the openneuro data repository. Participants provided their subjective ratings of surprise while listening to the *Paranoia* story in three runs (length 8 min 46 sec, 7min 32 sec, and 5 min 32 sec). Stimulus presentation and response collection were implemented using custom JavaScript code.

#### Study 2

##### Participants

We recruited 31, 30, 17 participants respectively for the English, Mandarin Chinese, and French version of the first two chapters of *The Little Prince* (English dataset: sex: 20 female, 11 male, 0 prefer not to say; mean age = 20.5 years, SD = 3.1, range = 19–45; Mandarin Chinese dataset: sex: 19 female, 11 male, 0 prefer not to say; mean age = 22.4 years, SD = 4.5, range = 19–28; French dataset: sex: 7 female, 10 male, 0 prefer not to say; mean age = 28.4 years, SD = 6.0, range = 20–65). Participants were recruited from different sources including SONA, flyers, and reaching out to groups that are eligible for the study criteria.

Power analysis for French ratings consistency was run by drawing subsamples of size m participants from the 17 participants listening to the story in French and calculate when the ISC’s 95% confidence interval will be stably equal to or above the ISC values observed in the sample for the English and Mandarin Chinese stories. We subsampled m (m from 5 to 17) participants for i times from the seventeen participants in the group who listened to the story in French and computed a leave-one-out ISC for each iteration *i*. The mean ISC value is calculated across all iteration *i* for each m. Iteration *i* for each m is the maximum number of non-overlapping draws of size m from N — C(m, 17). This analysis reveals that we achieved similar ISC strength compared to the story in English and Mandarin Chinese with a sample of N=17 (**Fig S1**). We thus proceeded with our sample size of 17 in the French story.

Based on the same a priori exclusion criterion for *Paranoia*, one participant was excluded from the story in English due to too few ratings. No participants were excluded from the Mandarin Chinese and French stories. This study was approved by the relevant University of Chicago Institutional Review Board, and participants gave informed consent and were compensated for their participation.

##### Task

Three separate groups of participants listened to *The Little Prince* and provided surprise ratings following the same procedure as *Paranoia*, while we also recorded their brain activities with functional near-infrared spectroscopy (fNIRS) and pupillometry data using an eye-tracking camera. The fNIRS and eye-tracking data were not analyzed here. Participants finished listening to the first two chapters of *The Little Prince* in one run. *The Little Prince* is a short novel centered on a young traveler’s encounters with characters across different planets and has been used in prior work as a naturalistic narrative stimulus. The first two chapters introduce the narrator’s childhood drawings and his initial encounter with *The Little Prince* in the desert, establishing the narrative setting and the central characters. Stimulus presentation and response collection were implemented using custom PsychoPy code.

##### Event segmentation

Annotator K.G. identified narrative boundaries in *Paranoia* at points marked by substantial shifts in narrative direction, such as changes in topic, setting, temporal context, or character focus (Park et al., 2025). Annotator Z.Z. segmented *The Little Prince* in English, while annotator M.C. and Z.Z subsequently matched these boundaries to the French and Mandarin Chinese translation to ensure alignment across language versions. These procedures resulted in 61 narrative events in Study 1 and 97 in Study 2. Note that the events in Study 2 of the same story played in different languages were matched at the semantic-level to make sure that each event contains that same information (e.g., the end of the first event for the English and Mandarin Chinese should be the same word/character rather than word/character with same index).

##### Measuring LLM-representational prediction error

We used Llama-3.1-8B (Touvron et al., 2024) to calculate representational prediction error for the story in Study 1 and the English and French stories in Study 2 (*Paranoia,* 3451 words; *The Little Prince*, 3102 words for English, 3062 for French). For the story in Mandarin Chinese in Study 2 (4953 characters), we used Qwen2.5-7B-Instruct (Yang et al., 2024) due to different tokenization and training corpus. Qwen2.5-7B-Instruct has a similar number of parameters and length of context window as Llama-3.1-8B.

The transcript was first segmented into whitespace-delimited words, and starting with the first 10 words, we incrementally revealed one word at a time. At each step, we asked LLMs to generate the subsequent *W*=1 tokens (subword units produced by the tokenizer; with the generation function parameters: top_k=50, temperature=1.2, max_new_tokens=*W*). We used generation length in tokens because the model’s predicted continuation is not known in advance and therefore cannot be segmented into words beforehand. This process was repeated *i*=30 times to capture the variety in text generation and yielded *T* time points (corresponding to each word-added step) for each *i*. At each time *T*, we extracted embeddings from the middle layer (layer 20 out of 32, 4096 features) and averaged the embeddings across *i*, forming a 4096-by-*T* matrix *E_p_*. We extracted embeddings for the corresponding *W* words in the actual story, forming a 4096-by-*T* matrix *E_a_*. At each time point *T,* we calculated the cosine dissimilarity between the LLM-predicted continuations (*E_p_*) and actual (*E_a_*) embedding.

We used middle-layer embedding because previous work has shown that middle layer embedding best aligned with brain representations (Caucheteux et al., 2022, 2023). Because generated continuations were defined in tokens, they did not always correspond exactly to *W* words. We nevertheless compared the generated continuations to the next *W* words of the transcript to approximate the upcoming linguistic content experienced by listeners (in words rather than tokens). To capture event-level surprise, we averaged LLM-surprise within each event.

##### Measuring self-reported surprise

We used whisperX (Bain et al., 2023) to extract transcripts timing from audio files, timestamping the onset and offset of each word in the transcript. To mirror the LLM-surprise analysis, we calculated word-to-word level human-rated surprise by interpolating the surprise value for each word by forward filling words between two ratings. We then z-scored each participant’s surprise rating and averaged the z-scored surprise time course across participants as a group-level consensus, which was then averaged within event to get one surprise value per event.

##### Measuring LLM-negative log-probability

By contrast to the token-level text prediction in representational prediction error, negative log-probability calculations are based on the observed transcript, where word boundaries are known and word-level alignment can be performed directly. Therefore, we calculated the negative log-probability value of a future horizon of *W* words (*W*=1) for each story. To do so, the full text was tokenized once using the LLM’s tokenizer (Llama3.1-8B for stories in English and French, Qwen2.5-7B-Instruct for the story in Mandarin Chinese). Token-level offset mappings were then used to align tokens to whitespace-defined words or characters in the transcript. Negative log-probability was then calculated for sliding target spans of length *W* words. For each position *t* in the story, beginning after an initial context of the first 10 words, the target span consisted of the next *W* words (*w_t_,…,w_t+W−1_*).

The LLM was run once on the full tokenized text, producing next-token probability distributions for every position. Token-level negative log-probability was then computed as the negative log probability assigned to each observed token given its preceding context. The total negative log-probability of the *W*-word span was defined as the sum of token-level negative log-probability values for all tokens corresponding to the target words, yielding a negative log likelihood −∑_i_log *p*(t_i_∣t_<i_) for each *W*. To do this, text offsets marking the position of each word segment were identified in the transcript, and tokenizer offset mapping the position of tokens were used to determine the sequence of tokens covering each word. For example, in the phrase “The little prince” the word “prince” spans text offsets 11–17 in the transcript. The tokenizer represents this phrase with two tokens, “prin” (11–15) and “ce” (15–17). The indices of the *W* target words are then used to identify the corresponding tokens covering those words.

##### fMRI datasets

We analyzed two existing fMRI datasets, one collected as 22 different participants listened to *Paranoia* and another while three separate groups of participants of size 49, 35, and 28 listened to the all chapters in the audio book *The Little Prince*. Only data recorded during the first two chapters of the audio book were analyzed here.

#### Paranoia story dataset

The raw MRI data associated with the story *Paranoia* were downloaded from OpenNeuro (https://openneuro.org/datasets/ds001338/versions/00002).

##### Participants

The dataset was described in detail in previous work (Finn et al., 2018). Twenty-three healthy adults were enrolled. One participant was excluded because of excessive head motion and self-reported sleep during the final portion of the story, yielding a final sample of 22 participants (11 female; age range = 19–35 years, mean = 27, SD = 4.4). All participants were right-handed, native English speakers with no reported neurological conditions and no psychoactive medication use at the time of scanning. All participants provided written informed consent in accordance with the Institutional Review Board of Yale University.

##### Task

In a 2-part study, participants visited the lab twice, where visit 1 was purely behavioral and visit 2 involved the MRI scan associated with the data used here. The second visit consisted of an MRI session, where the narrative stimulus was segmented into three separate functional runs (durations: 8:46, 7:32, and 5:32).

##### MRI data acquisition

All MRI data were acquired on a 3T Siemens TimTrio scanner at the Yale Magnetic Resonance Research Center. Following a brief localizer, a high-resolution T1-weighted anatomical image was collected using a magnetization-prepared rapid gradient echo (MPRAGE) sequence.

Functional images were obtained using a multiband T2*-weighted gradient-echo echo-planar imaging sequence (TR = 1000 ms; TE = 30 ms; voxel size = 2.0 mm isotropic; flip angle = 60°; bandwidth = 1976 Hz/pixel; matrix = 110 × 110; field of view = 220 × 220 mm; multiband factor = 4).

#### The Little Prince dataset

The raw MRI data associated with the story *The Little Prince* were downloaded from OpenNeuro (https://openneuro.org/datasets/ds003643/versions/2.0.7). We used the first two runs of the dataset where participants listened to the first two chapters.

##### Participants

The dataset was described in detail in previous work (Li et al., 2022).The English-language sample comprised 49 young adults (30 female; mean age = 21.3 years, SD = 3.6), all of whom were right-handed as assessed by the Edinburgh Handedness Inventory. Participants self-identified as native English speakers and reported no history of psychiatric, neurological, or medical conditions affecting cognitive function. All participants received financial compensation and provided written informed consent in accordance with protocols approved by the Cornell University Institutional Review Board.

The Mandarin Chinese sample included 35 young adults (15 female; mean age = 19.3 years, SD = 1.6), all of whom were right-handed. Participants self-identified as native Mandarin speakers and reported no history of psychiatric, neurological, or medical conditions affecting cognitive function. Participants were compensated and provided written informed consent under procedures approved by the Institutional Review Board of Jiangsu Normal University.

The French-language sample comprised 28 adults (15 female; mean age = 24.4 years, SD = 4.6), all of whom were right-handed. Participants self-identified as native French speakers and reported no history of psychiatric, neurological, or medical conditions affecting cognitive function. Written informed consent was obtained from all participants in accordance with the guidelines of the Regional Committee for the Protection of Persons Involved in Biomedical Research.

##### Task

Participants in the English and Mandarin Chinese datasets completed a single MRI session consisting of nine functional runs, each approximately 10 minutes in duration. In each run, participants passively listened to one segment of the audiobook, followed by four multiple-choice comprehension questions (36 questions in total) to verify attention and understanding. The questions were presented via a mirror mounted on the head coil, and responses were recorded using an MRI-compatible button box. Participants were monitored throughout scanning with an eye-facing camera, and the scanner operator provided brief alerts over the intercom if participants appeared drowsy or exhibited excessive movement. Short breaks were provided between runs, during which participants were instructed to remain still while resting. The full scanning session lasted approximately 2.5 hours, after which participants were compensated and dismissed. For the French dataset, regulatory constraints limited continuous time in the scanner to 1.5 hours; as a result, data acquisition was divided into two sessions separated by a 1–2 hour break outside the scanner.

##### MRI data acquisition

Scanner and acquisition parameters for the *The Little Prince* dataset have been described previously (Li et al., 2022). Data for the English and Mandarin Chinese participants were collected on a 3T GE Discovery MR750 scanner with a 32-channel head coil, whereas the French dataset was acquired on a 3T Siemens Magnetom Prisma Fit scanner with a 64-channel head coil. Functional images were acquired with a repetition time (TR) of 2000 ms, flip angle of 77°, a field of view of 240 × 240 mm, and an in-plane resolution of 3.75 × 3.75 mm and slice thickness of 3.8 mm.

### fMRI preprocessing

We used fMRIPrep to preprocess the *Paranoia* (Esteban et al., 2019). After standard preprocessing with fMRIPrep, we applied additional normalization, temporal filtering, and nuisance regression steps with custom scripts in Python. Functional volumes were rescaled to a common mean intensity using FSL’s fslmaths (global mean set to 10,000). To mitigate low-frequency scanner drift and physiological trends, we generated nuisance regressors implementing a high-pass filter with a 128-s cutoff (0.0078 Hz) using AFNI’s 1dBport, followed by formatting with 1d_tool.py. These regressors were included in subsequent regression models to remove low-frequency components from the BOLD signal. We then regressed out the covariates of no interest from the data by including the following regressors: mean signal from two eroded masks (ventricles and white matter), global signal, and a 24-parameter motion model (6 motion parameters, 6 temporal derivatives and their squares). We defined a priori to censor volumes with head motion parameter derivatives’ Euclidean norm surpassing 0.50 from the time series.

We used the preprocessed data in *The Little Prince* openneuro repository for the story in English, Mandarin Chinese and French. The preprocessing pipeline has been described in detail previously, we briefly summarize the key steps here. Anatomical (T1-weighted) images were skull-stripped using AFNI’s 3dSkullStrip and nonlinearly aligned to the Montreal Neurological Institute (MNI) N27 template. The aligned anatomical images were used to generate gray matter masks for subsequent analyses. For functional data, the first four volumes of each run were discarded to allow for T1 equilibration. Time series were corrected for slice timing differences (3dTshift), despiked (3dDespike), and motion corrected by aligning each volume to the mean functional image of the run (3dvolreg). The volume-registered functional data were then nonlinearly aligned to the MNI template. Multi-echo independent components analysis (ME-ICA) was applied to remove motion-, physiological-, and scanner-related artifacts. Finally, functional images were resampled to 2 mm isotropic resolution (3dresample).

We parcellated the brain into 268 regions using Shen 268-node functional brain atlas using 3dNetCorr in AFNI. The atlas was generated using a group-level, graph-theoretic parcellation approach that grouped voxels into nodes based on maximal similarity of their time series (Shen et al., 2013). Functional data were resampled into MNI space at 2 × 2 × 2 mm resolution using AFNI’s 3dresample.

#### Measuring a neural signature of surprise

Previously, we developed the surprise edge-fluctuation-based predictive model (EFPM), a brain network model whose interactions, measured via fMRI, predicted surprise in both active learning and passive viewing tasks (Zhang et al., 2024). This network comprises two individual networks — high surprise network and low surprise network — where the interactions in the high surprise network tend to get stronger at surprising moments, and the interactions in the low surprise network tend to get weaker at surprising moments.

We analyzed two existing fMRI datasets, one collected as 22 different participants listened to *Paranoia* and another while 49, 35, and 28 participants listened to *The Little Prince* in three different languages. In contrast to the adaptive learning task (McGuire et al., 2014) performed by participants in the fMRI dataset used to train the surprise EFPM model, the passive listening task did not involve visual input or motor responses. We thus excluded visual and motor brain regions from our original EFPM, resulting in 976 edges in the lesioned high surprise network (976/1115=87.5% of the original network) and 772 edges in the lesioned low surprise network (772/1216=63.5% of the original network). Following our previous work (see *Methods* in Zhang et al., 2024) to obtain a network strength score for each TR, we applied binary masks corresponding to the high- and low-surprise EFPM networks to the edge-wise co-fluctuation time series. For each network, we averaged co-fluctuation values across the edges included in the mask at each TR. The resulting surprise EFPM score was defined as the difference between the mean co-fluctuation of the high-surprise network and that of the low-surprise network (high-surprise minus low-surprise) for each participant and TR. We located the onset of offset of each event in the story, assigned each event to a TR and then averaged the network strength within that event for each participant. We then averaged the resulting event-level EFPM score time courses across participants to get one score per event.

#### Relating LLM, self-reported, and brain-predicted surprise

To test whether LLM-representational prediction error tracks human surprise measured both behaviorally and neurally, we built regression models for each of the four stories. To assess the relationship between event-level LLM-representational prediction error and human-rated surprise, we ran the model below:

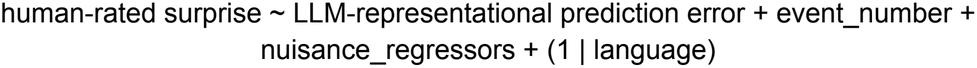

To assess the relationship between event-level human-rated surprise and brain EFPM-predicted-surprise, we ran the model below:

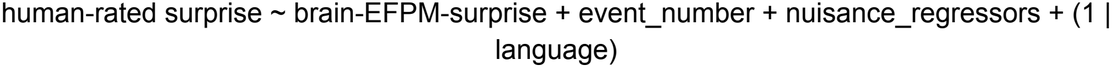

Lastly, to assess the relationship between event-level LLM-representational prediction error and brain EFPM-predicted-surprise, we ran the model below:

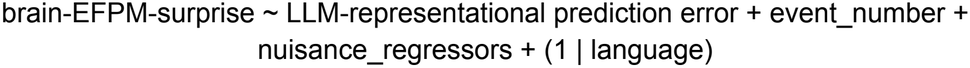

For regression models that involve LLM measures, we ran a separate model for each computation method (representational prediction error or negative log-probability) and each horizon *W* (1 or 10 words into the future), resulting in four models assessing the relationship between human-rated surprise and LLM-representational prediction error, four models assessing the relationship between brain EFPM-predicted-surprise and LLM-surprise, and one model assessing the relationship between brain EFPM-predicted-surprise and human-rated-surprise. For regression models that involve brain EFPM-predicted-surprise, we accounted for hemodynamics lag by shifting the time course for human-rated surprise or LLM-surprise by the number of TRs that equals to 6 seconds, timing of the peak of the canonical hemodynamics function, before entering them into the regression models. In Study 2, the main analysis focused on the averaged values across languages, while we also ran separate models for the story in each language (supplementary information). All regression models were fitted with function sm.OLS() in Python.

We controlled for low-level acoustic/prosodic properties of the narration as nuisance regressors, including pitch (F0 in semitones: ‘F0semitoneFrom27.5Hz_sma3nz’), intensity (loudness: ‘Loudness_sma3’), and voice quality (jitter: ‘jitterLocal_sma3nz’), as well as formant frequencies (F1–F3: ‘F1frequency_sma3nz’,’F2frequency_sma3nz’,’F3frequency_sma3nz’) reflecting vocal-tract resonance/articulation. These nuisance regressors were extracted from the package opensmile in Python (Eyben et al., 2010).

#### Assessing statistical significance

Significance was assessed non-parametrically by randomly permuting one of the variables in the regression models at the event level 1000 times and obtaining the *t*-statistics in the regression model. Non-parametric *p* was calculated as follows:

Two-tailed *p* = (1 + number of abs(null values) ≥ abs(observed value)) / (1 + 1000).

A threshold of *p* < 0.05 was used to determine the significance.

## Acknowledgements

We thank Li, J., Bhattasali, S., Zhang, S., Franzluebbers, B., Luh, W., Spreng, R. N., Brennen, J., Yang, Y., Pallier, C., & Hale, J. for sharing the MRI data associated with *The Little Prince* on openneuro. We thank Finn, E. S., Corlett, P. R., Chen, G., Bandettini, P. A., & Constable, R. T. for sharing the MRI data associated with *Paranoia* on openneuro and Finn, E. S. for creating the custom story and sharing it with the MRI data. We thank M. Chidharom for helping segment the French version of the story into matching narrative events. The research was supported by “AI Pillar: New Forms of Socio-Cognitive AI Initiative” awarded by the University of Chicago and National Science Foundation BCS-2043740 and Alfred P. Sloan Research Fellowship in Neuroscience FG-2022-19032 to M.D.R. and resources provided by the University of Chicago Research Computing Center.

## AI Acknowledgements

We used Claude Sonnet 4.6 (Anthropi, PBC) for four purposes during the preparation of the manuscript: troubleshooting eye-tracker connection in our experimental script, debugging script for extracting negative log-probability from LLMs, understanding efficient use of limited GPU resources to generate representational prediction error from LLMs embeddings, generating suggestions for where and how to condense texts to reduce word count during manuscript preparation.

## Author Contributions Statement

Z.Z., Y.L. and M.D.R. conceptualized the study. Z.Z. coded the experiment. Z.Z. and I.S. collected the data. J.P. and K.G. shared the event segmentation data for study one. Z.Z. curated and analysed the data. Y.L. and M.D.R. acquired funding and supervised the research. Z.Z., Y.L. and M.D.R. wrote the paper.

## Data, Materials, and Software Availability

Data and analysis code associated with this paper will be made available upon publication. The Little Prince fMRI dataset is available at: https://openneuro.org/datasets/ds003643/versions/2.0.7 (Li et al., 2022). Paranoia fMRI dataset is available at: https://openneuro.org/datasets/ds001338/versions/00002 (Finn et al., 2018).

