## Supplemental Figures and Tables for "Surprise in the Mind and Brain Tracks Representational Prediction Error in Large Language Models"

### Supplemental Material

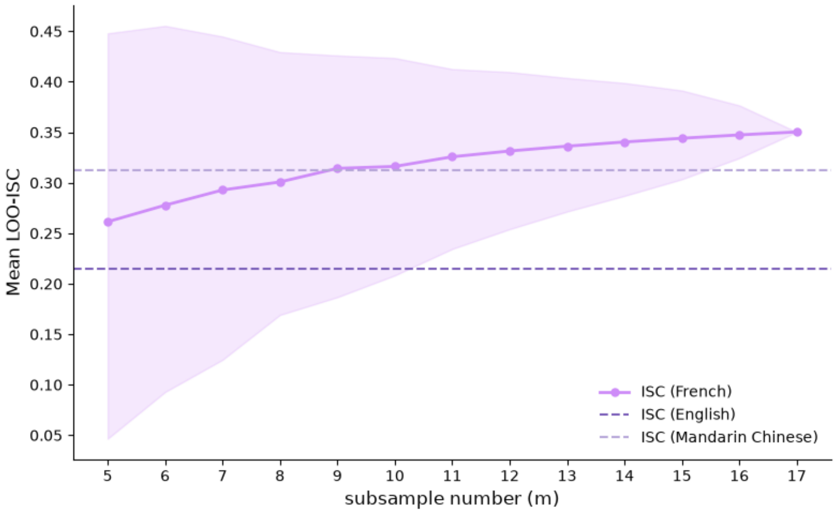


**Supplementary Figure 1.** Power analysis of the group of participants who listened to The Little Prince in French (N=17) compared to those who listened in English (N=30) and Mandarin Chinese (N=30). We subsampled m (m from 5 to 17) participants for i times from the seventeen participants in the group who listened to the story in French and computed a leave-one-out ISC for each iteration i. The mean ISC value is calculated across all iteration i for each m. Iteration i is the maximum number of non-overlapping draws of size m from N, that is, C(m, 17).

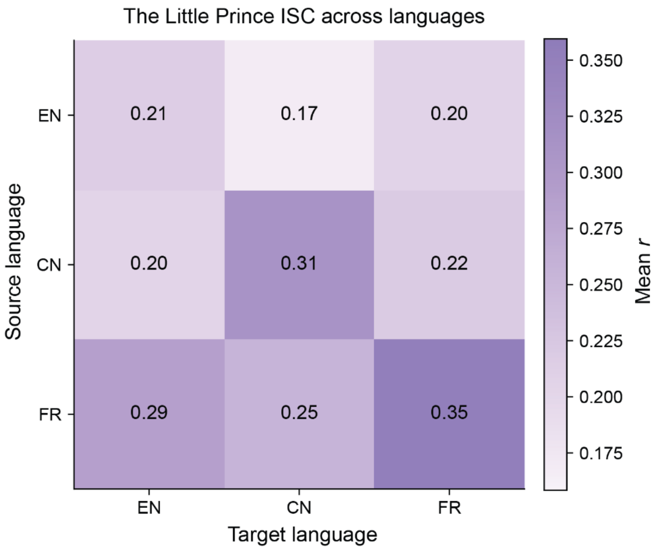


**Supplementary Figure 2.** Self-reported surprise intersubject correlation (ISC) in The Little Prince across three languages (English, Mandarin Chinese, French). The vertical labels note the source language and the horizontal labels note the target language. The diagonal notes the leave-one-out ISC that takes the average of the Pearson correlation between every participant’s rating with the average of all other participants in that language. The off-diagonal cells note the

ISC that takes the average of the Pearson correlation between every participant’s rating in the source language with the average of all participants in the target language.

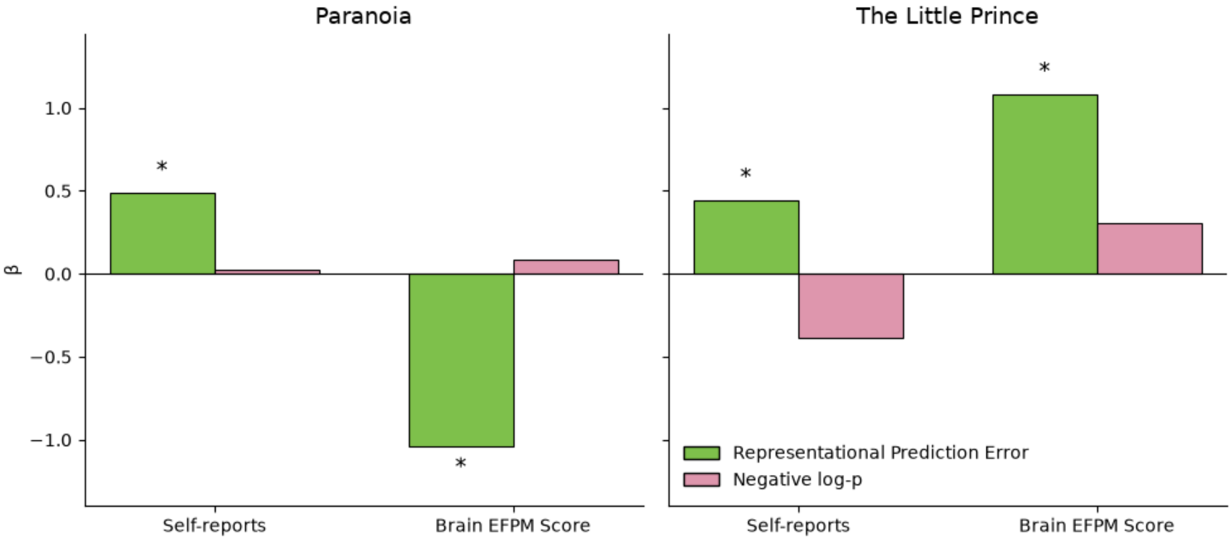


**Supplementary Figure 3.** Relationships between LLM-derived representational prediction error or negative log-probability and human surprise across narratives. Bars show $\beta$ values from regression models relating LLM representational prediction error or negative log-probability to self-reported surprise (purple), to brain-network-based estimates of surprise (blue). For *The Little Prince*, language was included as a random effect in mixed effects models. Asterisks denote statistically significant effects ($p < .05$).

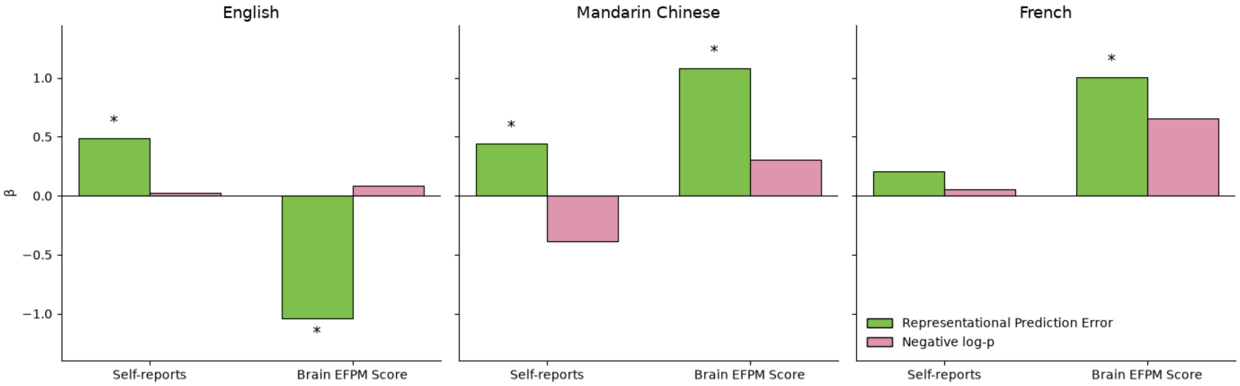


**Supplementary Figure 4.** Model-behavior-brain relationships for all languages in *The Little Prince*. Regression results ($\beta$ values) are shown separately for English (EN), Mandarin Chinese (CN), and French (FR). Purple bars indicate relationships between LLM-derived representational prediction error and self-reported surprise, and blue bars indicate relationships between LLM-derived representational prediction error and the neural surprise signal derived from the edge-fluctuation-based predictive model (EFPM). Statistically significant relationships were marked with an asterisk ($p < .05$).

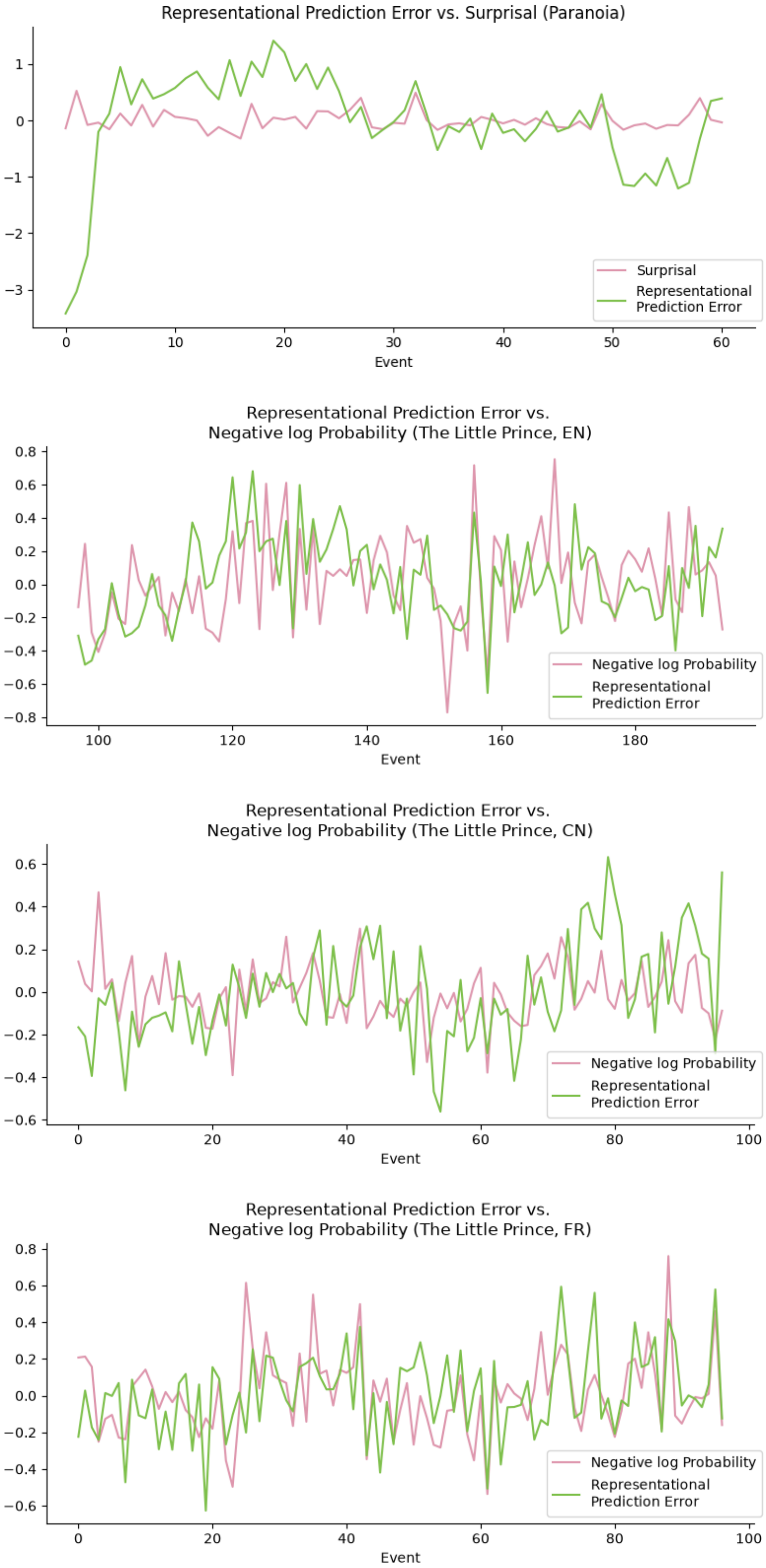


**Supplementary Figure 5.** LLM-representational prediction error vs. negative log-probability in each separate story in the order of Paranoia, The little prince (EN, CN, FR).

| **Measure** | ***Rho*** | ***p*** |
| --- | --- | --- |
| Representational prediction error | 0.457* | 0.001 |
| Negative log-probability | 0.826* | 0.001 |

**Supplementary Table 1.** Relationship between measures in LLMs that is (Qwen2.5-7B-Instruct) and is not (Llama3.1-8B) trained on Chinese text corpora.

| | MF | FP | DMN | SubcortCere |
| --- | --- | --- | --- | --- |
| MF | 20 | | | |
| FP | 85 | 38 | | |
| DMN | 42 | 62 | 2 | |
| SubcortCere | 69 | 107 | 51 | 84 |

| | MF | FP | DMN | SubcortCere |
| --- | --- | --- | --- | --- |
| MF | 36 | | | |
| FP | 12 | 106 | | |
| DMN | 11 | 10 | 26 | |
| SubcortCere | 40 | 51 | 48 | 260 |

**Supplementary Table 2.** Lesioned surprise brain network anatomy for the high (top) and low (bottom) surprise network. The abbreviations are specified as medial frontal (MF), frontoparietal (FP) and default mode (DMN), subcortical/cerebellum (SubcortCere).

| **Story** | ***Rho*** | ***p*** |
| --- | --- | --- |
| Paranoia | 0.256* | 0.045 |
| The Little Prince | 0.334* | 0.002 |

**Supplementary Table 3.** Relationship between LLM-derived representational prediction error and negative log-probability calculated as the Spearman *Rho* in both stories. Representational prediction error and negative log-probability values for *The Little Prince* story were averaged across languages.

| **Story** | ***Rho*** | ***p*** |
|---|---|---|
| The Little Prince (English) | 0. 314* | 0.002 |
| The Little Prince (Mandarin Chinese) | 0.175 | 0.112 |
| The Little Prince (French) | 0.453* | 0.001 |

**Supplementary Table 4.** Relationship between LLM-derived representational prediction error and negative log-probability calculated as the Spearman Rho in *The Little Prince* in all languages.

| **Story** | **Measure** | $\beta$ | ***p*** |
|---|---|---|---|
| The Little Prince (EN) | Representational Prediction Error | 0.488* | 0.001 |
| | Negative log-probability | 0.027 | 0.804 |
| The Little Prince (CN) | Representational Prediction Error | 0.455* | 0.012 |
| | Negative log-probability | -0.387 | 0.186 |
| The Little Prince (FR) | Representational Prediction Error | 0.207 | 0.327 |
| | Negative log-probability | 0.057 | 0.749 |

**Supplementary Table 5.** Representational Prediction Error and Negative log-probability vs. self-reported surprise across all languages in *The Little Prince*.

| **Story** | **Measure** | $\beta$ | ***p*** |
|---|---|---|---|
| Paranoia | Representational Prediction Error | 0.204* | 0.001 |
| | Negative log-probability | -0.428 | 0.091 |
| The Little Prince | Representational Prediction Error | 0.380* | 0.001 |
| | Negative log-probability | 0.003 | 0.965 |

**Supplementary Table 6.** Representational Prediction Error and Negative log-probability vs. self-reported surprise across both stories. Language in *The Little Prince* was included as a random effect.

| Story | Measure | $\beta$ | $p$ |
| --- | --- | --- | --- |
| Paranoia | Representational Prediction Error | 0.331* | 0.042 |
| | Negative log-probability | -0.288 | 0.717 |
| The Little Prince | Representational Prediction Error | 0.373 | 0.129 |
| | Negative log-probability | 0.167 | 0.542 |

**Supplementary Table 7.** Representational Prediction Error and Negative log-probability vs. brain EFPM score across both stories. Language in *The Little Prince* was included as a random effect.

| Story | Measure | $\beta$ | $p$ |
| --- | --- | --- | --- |
| The Little Prince (EN) | Representational Prediction Error | -1.036* | 0.014 |
| | Negative log-probability | 0.088 | 0.818 |
| The Little Prince (CN) | Representational Prediction Error | 1.083* | 0.009 |
| | Negative log-probability | 0.309 | 0.661 |
| The Little Prince (FR) | Representational Prediction Error | 1.007* | 0.018 |
| | Negative log-probability | 0.654 | 0.147 |

**Supplementary Table 8.** Representational Prediction Error and Negative log-probability vs. brain EFPM score across all languages in *The Little Prince*.

Additionally, when we tested this alignment with representational prediction error calculated from Llama 3.1-8B, the model we used for the story played in English and French and was not trained on Chinese characters and corpora, representational prediction error did not align with self-reports ($\beta_{W=1}=0.023$, $p=0.903$).
